# The humoral immune response to *Fusobacterium animalis* and *Fusobacterium nucleatum*

**DOI:** 10.64898/2026.12.16.774349

**Authors:** Petra Jozsa, Cody A. Despins, Tracy S. Lee, Nicholas J.P Viegas, Gian Luca Negri, William Tan, Lauren K. Brais, Kimmie Ng, Marios Giannakis, David Schaeffer, Gregg B. Morin, Scott D. Brown, Robert A. Holt

**Affiliations:** Department of Basic and Translational Research; BC Cancer Research Institute; 675 W 10th Ave, Vancouver, BC, V5Z 1L3; Canada; Department of Molecular Biology and Biochemistry; Simon Fraser University; SSB8166 – 8888 University Drive, Burnaby, BC, V5A 1S6; Canada; Interdisciplinary Oncology Program; University of British Columbia; 675 W 10th Ave, Vancouver, BC, V5Z 1L3; Canada; Department of Medical Oncology, Dana-Farber Cancer Institute; 450 Brookline Avenue, Boston, MA 02215; United States; Division of Anatomic Pathology, Vancouver General Hospital, 899 W 12th Ave, Vancouver, BC, V5Z 1M9, Canada; Department of Pathology and Laboratory Medicine, University of British Columbia, Vancouver, BC, Canada; Department of Medical Genetics; University of British Columbia; C201 – 4500 Oak Street, Vancouver, BC, V6H 3N1; Canada

**Keywords:** oncomicrobes, antigen discovery, vaccines, biomarkers, IP-MS

## Abstract

*Fusobacterium* spp. are emerging co-factors in colorectal cancer (CRC) pathogenesis. This study characterized antibody responses to *Fusobacterium animalis* 7-1 (*Fa* 7-1) and *Fusobacterium nucleatum* 23726 (*Fn* 23726) in mice vaccinated with whole-cell O_2_-killed *Fa* 7-1 or *Fn* 23726, and in human subjects naturally exposed to *Fusobacterium* spp. In ELISA assays, vaccinated mice exhibited stronger responses to *Fa* 7-1 than *Fn* 23726, with little cross-reactivity. Human plasma reacted to both strains, consistent with prior exposure to *Fa* and *Fn*, but reactivity to *Fa* 7-1 was higher. We used mouse sera and human plasma to immunoprecipitate antibody-bound proteins from *Fa* 7-1 and *Fn* 23726 lysate and identified them by mass spectrometry. Autotransporters were the most enriched class of antibody targets in mice and humans, including the well-characterized *Fusobacterium* virulence factors Fap2 and RadD. The immunodominant antigens identified in this study may inform the development of serological biomarkers and subunit vaccines against *Fusobacterium*.

## Introduction

*Fusobacterium* spp. are ubiquitous in the human oral cavity where they play a central role in biofilm formation, including dental plaque development, through coaggregation with a variety of other bacteria (1). *Fusobacterium* spp. that escape the oral cavity can disseminate hematogenously (2), colonize distant sites and initiate or exacerbate disease. *Fusobacterium* spp. are associated with inflammatory bowel disease (3), appendicitis (4), endometriosis (5), adverse pregnancy outcomes (6,7), and several cancer types (8–12), particularly colorectal cancer (CRC) (13,14), the focus of the current study.

Regarding taxonomy, the *Fusobacterium nucleatum* species complex was historically comprised of five subspecies (*animalis, nucleatum, polymorphum, vicentii*, and *watanabei)* which are genetically and antigenically distinguishable (15,16), and have recently been reclassified as species (15). *Fusobacterium animalis* (*Fa*, previously *Fusobacterium nucleatum* subsp. *animalis*) is most virulent and most enriched in the CRC setting (16). Tumor localization of *Fa* is facilitated by its surface lectin Fap2, which binds the tumor-associated carbohydrate GalGalNAc (the Thomsen-Friedenreich antigen), enabling selective attachment and enrichment within tumors (17). Similarly, RadD contributes to tumor enrichment through CD147 binding (18). Another key adhesin, FadAc, binds E-cadherin on colonic epithelial cells, activating β-catenin/WNT signaling to promote inflammation, cell proliferation, and tumor growth (19,20). Further, increased *Fusobacterium* spp. tumor burden is associated with reduced CD3^+^ T cell infiltration (21), chemoresistance (22), metastasis (23,24), risk of cancer recurrence (25) and poor patient outcomes (26). Fap2 and RadD may play a role in mediating these immunosuppressive properties. Fap2 binds the inhibitory receptor TIGIT on T-cells and natural killer (NK) cells, reducing their cytotoxic activity (27), and RadD binds the inhibitory receptor Siglec-7 on NK cells, impairing anti-tumor immune responses (28,29).

An effective vaccine or other immune intervention against *Fusobacterium* spp. would be a useful research tool to better understand the relationship between tumor colonization and tumor promotion, and could be clinically relevant for treatment or prevention. Antibiotics are not well suited to this indication because they are short acting, non-specific, and also carry the risk of severe dysbiosis and treatment resistance with long term use. Vaccine development is facilitated by an understanding of which bacterial proteins elicit the strongest host immune responses and how immunogenicity varies among clinically relevant strains, questions which have not been evaluated with precision for *Fusobacterium* spp. Validated antigens may also improve serological diagnostics, building on the potential of anti-*Fusobacterium* antibodies as CRC biomarkers (30).

In this study we evaluated sera from murine models and plasma from human subjects for antibodies reactive to two *Fusobacterium* strains; *Fa* 7-1 and *Fusobacterium nucleatum (Fn)* 23726. Sera from mice vaccinated with either of the two *Fusobacterium* strains were compared to sera from unvaccinated control mice, as well as to plasma from healthy human subjects and patients with gastrointestinal cancers. We first used indirect ELISA and hemagglutination assays to evaluate cross-reactivity of antibody responses to the two *Fusobacterium* strains. We then deployed immunoprecipitation coupled with data-independent acquisition (DIA) mass spectrometry (IP-MS) to identify immunodominant *Fusobacterium* proteins recognized by antibodies present in *Fusobacterium*-vaccinated mice, and the most seroreactive CRC patients. These approaches allowed us to precisely and comprehensively evaluate antibody responses to *Fusobacterium* spp. antigens by different hosts. In vaccinated mice, antibody responses preferentially targeted outer membrane proteins, and to an even greater extent, autotransporter proteins, many of which were *Fa* 7-1 and *Fn* 23726 1:1 orthologs. Many of the surface antigens that elicited strong antibody responses in vaccinated mice (for example TraT, various OmpA family proteins, and the well-characterized autotransporters and *Fusobacterium* virulence factors, Fap2 and RadD) were also found to be immunodominant in naturally-exposed human cohorts.

## Results

### Murine antibodies to Fusobacterium show specificity for Fusobacterium strains

C57BL/6J-A0201 mice were prime-boost vaccinated with 5×10^6^ CFU equivalents of whole-cell O_2_-killed *Fusobacterium* (Fig. 1A), and blood was collected 14 days following boost. Sera from mice vaccinated with *Fa* 7-1, *Fn* 23726, or unvaccinated controls were analyzed by indirect ELISA for IgG antibodies against *Fa* 7-1 lysate. Mice vaccinated with *Fa* 7-1 exhibited strong antibody binding to *Fa* 7-1 lysate, whereas mice vaccinated with *Fn* 23726 did not (Fig. 1B). In another experiment, to test for neutralizing antibody activity, C57BL/6J mice were prime-boost vaccinated with 2.5×10^8^ and 1×10^8^ CFU equivalents, respectively, of whole-cell O_2_-killed *Fa* 7-1. Blood was collected 13 days following boost to isolate sera. Neutralizing antibody activity was measured by assessing inhibition of *Fusobacterium*-mediated hemagglutination, whereby *Fa* 7-1 or *Fn* 23726 were pre-treated with pooled serum from *Fa* 7-1 vaccinated mice before incubating with sheep red blood cells (RBCs). Serum from *Fa* 7-1 vaccinated mice exhibited strong inhibition of *Fa* 7-1 mediated hemagglutination but minimal inhibition of *Fn* 23726 mediated hemagglutination (Fig. 1C), demonstrating the strain-specific nature of the pan antibody response to *Fusobacterium*.

**Figure 1.**
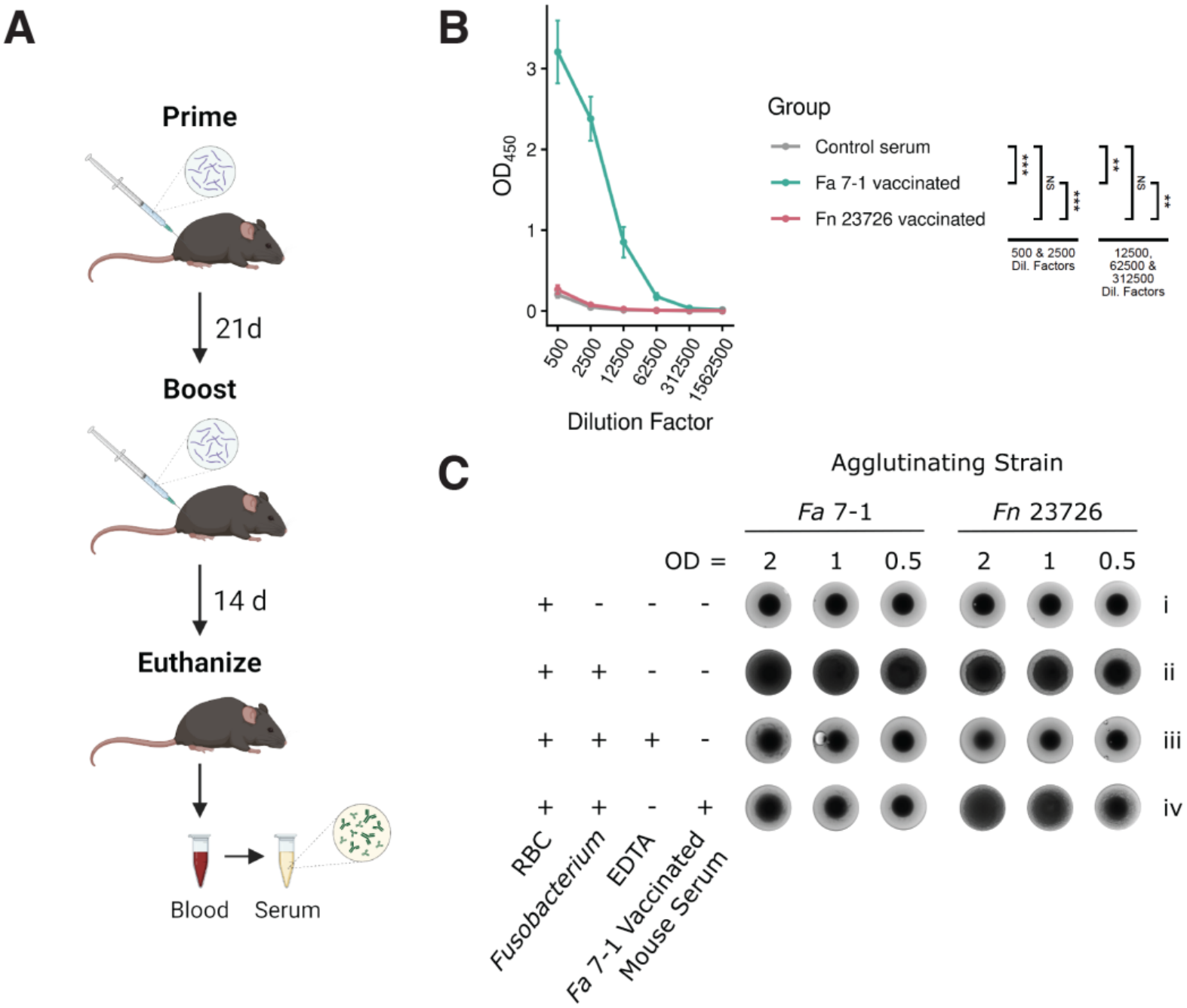
Whole-cell *Fusobacterium* vaccination elicits a strong antibody response in mice that is strain-specific. **A)** Schematic of murine vaccination strategy using whole-cell O_2_-killed *Fusobacterium* spp. preparations delivered via intramuscular or intravenous injections. Mice were prime vaccinated, then boosted 21 days later. 14 days post-boost vaccination, mice were euthanized and blood was collected for serum isolation. Figure was made using BioRender.com. **B)** Binding antibodies in immune serum from whole-cell vaccinated mice are strain specific. Mice were prime-boost vaccinated with 5×10^6^ CFU equivalents of whole-cell O_2_-killed *Fa* 7-1 or *Fn* 23726 intramuscularly. Antibody titers in serum from unvaccinated (n=3) and vaccinated (n=4 per *Fusobacterium* spp. strain) mice were measured individually via indirect ELISA using plates coated with *Fa* 7-1 lysate. Points represent the mean OD_450_, and error bars represent standard error of the mean. **C)** Inhibition of hemagglutination by immune serum from *Fa* 7-1-vaccinated mice. Mice were prime vaccinated with 2.5×10^8^ CFU equivalents, then boosted 21 days later with 1×10^8^ CFU equivalents of whole-cell O_2_-killed *Fa* 7-1 intravenously. i) Non-agglutinated sheep red blood cells (RBCs) “button” in round-bottom wells. ii) *Fa* 7-1 and *Fn* 23726 agglutinates RBCs, forming a diffuse lattice-like structure. This is mediated by *Fusobacterium* adhesins and is dose-dependent (OD_600_ is indicated). iii) Hemagglutination can be inhibited by EDTA. *Fa* 7-1 or *Fn* 23726 was pre-incubated with EDTA at a final dilution of 25 mM before incubation with 1% final RBCs. iv) Hemagglutination is inhibited by serum from mice vaccinated with an O_2_-killed whole-cell *Fa* 7-1 vaccine. There is minimal cross-strain inhibition. *Fa* 7-1 or *Fn* 23726 was pre-incubated with heat-inactivated pooled serum at a final dilution of 1/10 before incubation with 1% final RBCs.

### Autotransporters dominate the response to Fusobacterium following whole-cell vaccination

To identify *Fusobacterium* antigens, sera from C57BL/6J-A0201 mice vaccinated with whole-cell O_2_-killed *Fa* 7-1 or *Fn* 23726 (Fig.1A) were incubated with lysate from either strain, and antibody-bound proteins were isolated via immunoprecipitation using protein A/G paramagnetic beads. The eluted proteins were assessed first by SDS-PAGE, then analyzed separately by tandem mass spectrometry (Fig. 2A). Sera from unvaccinated mice were used as the controls for the IP-MS experiments.

**Figure 2.**
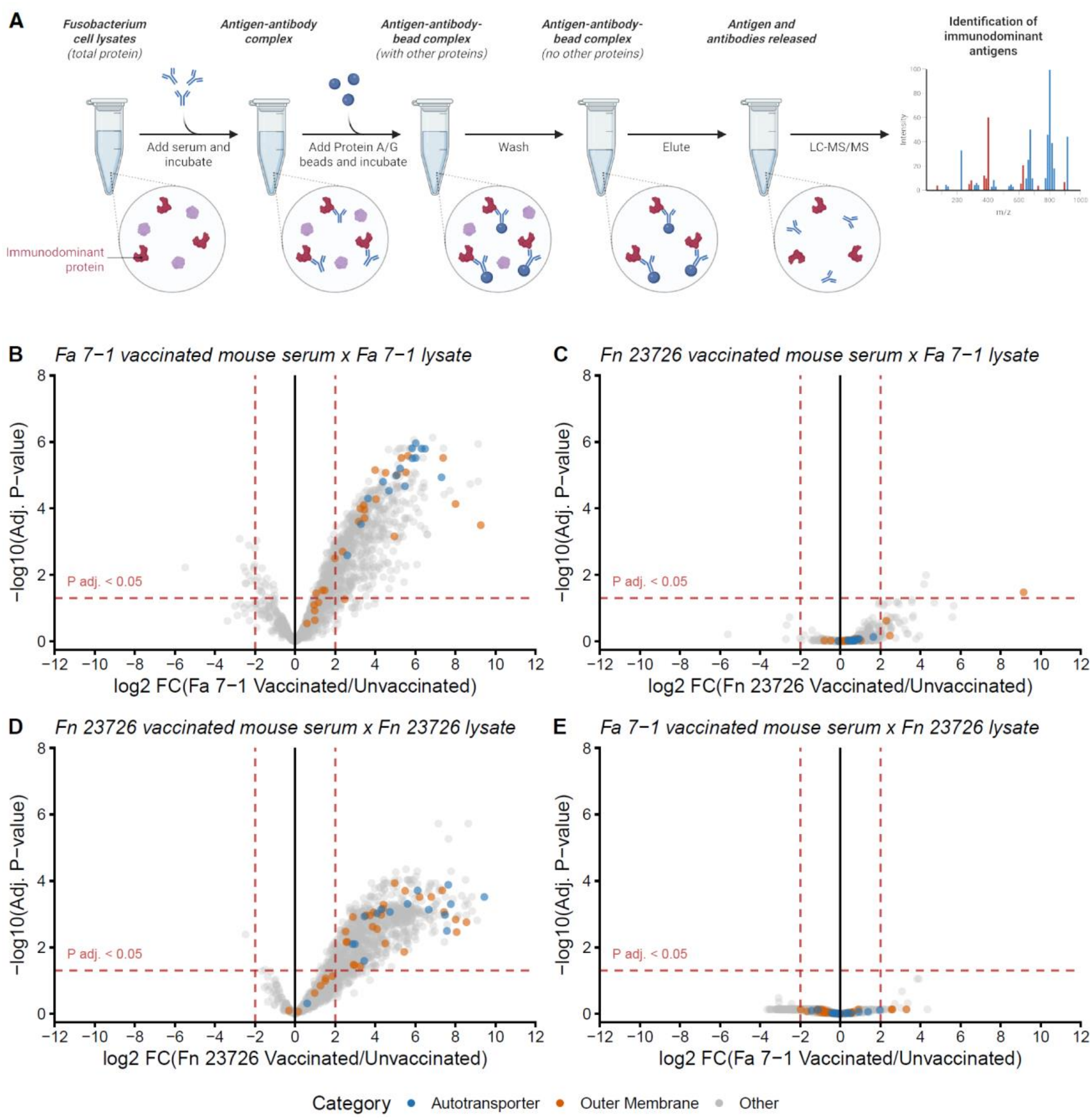
IP-MS identification of immunodominant antigens following whole-cell *Fusobacterium* vaccination in mice. **A)** Workflow for IP-MS based identification of *Fusobacterium* immunodominant proteins. Figure was made using BioRender.com. **B-E)** Volcano plots showing the results of differential enrichment analysis of whole-cell vaccinated to unvaccinated comparisons of proteins identified by IP-MS. Thresholds (adjusted p < 0.05 and abs(log_2_ fold change) > 2) are shown as red dashed lines. Blue points represent proteins identified with the keyword “autotransporter” present in their proteome entry name. Orange points represent proteins with a cellular localization predicted by PSORTb as “outer membrane.”

SDS-PAGE revealed prominent high molecular-weight bands in matched serum-lysate pairings (*Fa* 7-1 vaccinated mouse sera with *Fa* 7-1 lysate; *Fn* 23726 vaccinated mouse sera with *Fn* 23726 lysate) (Supplementary Fig. S1 & S2). These bands were largely absent in unmatched serum-lysate pairings, unvaccinated controls, and no-serum controls. Unmatched serum-lysate pairings and unvaccinated controls instead showed bands present at ∼25 and ∼50 kDa only, which were Ig light and heavy chains, respectively.

Differential enrichment (DE) analysis of the IP-MS data (Supplementary File S1) was performed using DEqMS (v1.30.0) (31). We used cutoffs of log_2_ fold change > 2 and, adjusted *p* < 0.05 to identify nominally enriched proteins in each matched serum-lysate pair. DE analysis of *Fa* 7-1 vaccinated sera and *Fa* 7-1 lysate identified 672 enriched proteins (Fig. 2B). Similarly, DE analysis of *Fn* 23726-vaccinated sera and *Fn* 23726 lysate identified 875 enriched proteins (Fig. 2D). Autotransporters were observed to be highly and significantly enriched candidate proteins in both *Fa* 7-1 and *Fn* 23726, compared to all other detected proteins (Wilcoxon-rank sum test, *p* < 1.0×10^-5^). This enrichment of autotransporters was also highly significant when compared to non-autotransporter outer membrane proteins specifically (*p* < 0.05 in both *Fa* 7-1 and *Fn* 23726). These results highlight autotransporters as a class of surface proteins that are key immunodominant targets in mice following whole-cell *Fusobacterium* exposure. Notably, non-matched serum-lysate pairings showed very little enrichment of any proteins (Fig. 2C/E), further emphasizing the lack of cross-reactivity in responses to *Fa* 7-1 and *Fn* 23726, as previously observed in the ELISA and SDS-PAGE analysis.

The subset of enriched proteins that were categorized as autotransporters or outer membrane proteins were visualized in heatmaps, showing log_2_ protein abundances for matched serum-lysate pairs (Fig. 3A/B). Within these datasets, significant hits included virulence proteins such as the autotransporters Fap2 (log_2_ FC = 5.24 and 7.77 in *Fa* 7-1 and *Fn* 23726, respectively) and RadD (log_2_ FC = 5.48 and 7.58 in *Fa* 7-1 and *Fn* 23726, respectively), and key outer-membrane proteins such as FomA (log_2_ FC = 5.64 and 8.06 in *Fa* 7-1 [FSDG_RS08550] and *Fn* 23726 [C4N14_RS03775], respectively, as identified via BLASTp (v2.9.0+) (32) search of each proteome using the named *Fn* 25586 FomA protein Q47903. Many autotransporters identified here have not previously been characterized experimentally and should be explored in future studies.

**Figure 3.**
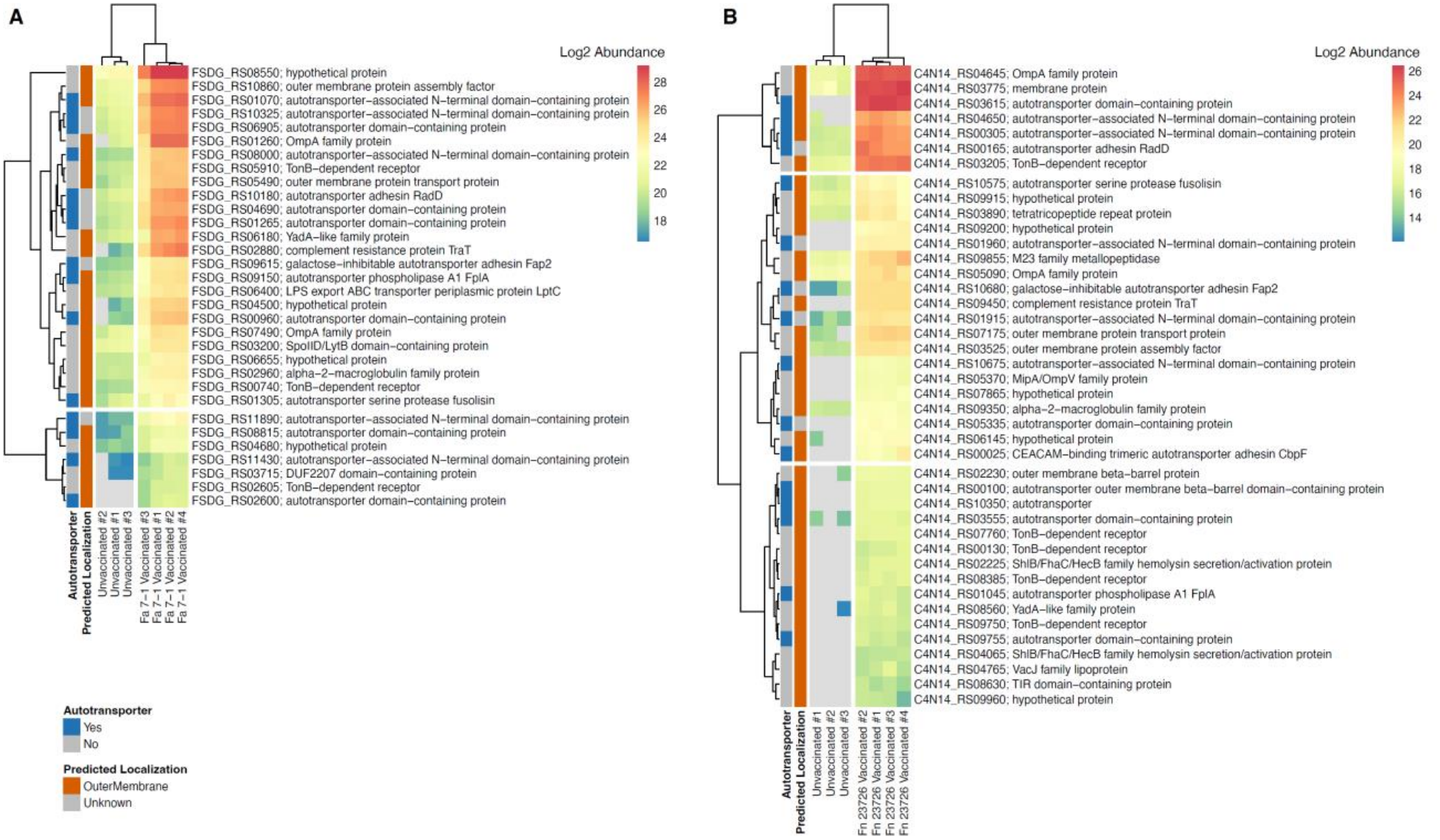
Top immunodominant *Fusobacterium* proteins identified by IP-MS. Heatmaps of differentially enriched autotransporters and outer membrane proteins, for **A)** *Fa* 7-1 vaccinated mouse serum immunoprecipitation of *Fa* 7-1 lysate and **B)** *Fn* 23726 vaccinated mouse serum immunoprecipitation of *Fn* 23726 lysate. Heat represents the log_2_ protein abundances, with grey representing undetected proteins. Heatmaps were clustered by both row and column.

Next, we explored the homology of the proteins that were revealed to be immunodominant in both *Fusobacterium* strains of interest, using a reciprocal best BLAST hit (RBH) approach. Briefly, the “easy-rbh” function of MMseqs2 (v18.8cc5c) (33) was used, with default settings, and the two reference proteomes NZ_CP007062 (*Fa* 7-1) and NZ_CP028109 (*Fn* 23726) as inputs. A total of 1,683 orthologs were identified between the two reference proteomes. Of the 672 *Fa* 7-1 and 875 *Fn* 23726 enriched proteins, a total of 359 were 1:1 orthologs (Supplementary Table S1). Four of the ten most highly enriched 1:1 orthologous *Fa* 7-1:*Fn* 23726 pairs were autotransporters, including Fap2 and RadD (Fig. 4). Whether antibody responses to orthologous antigens are directed at the same epitopes remains to be determined.

**Figure 4.**
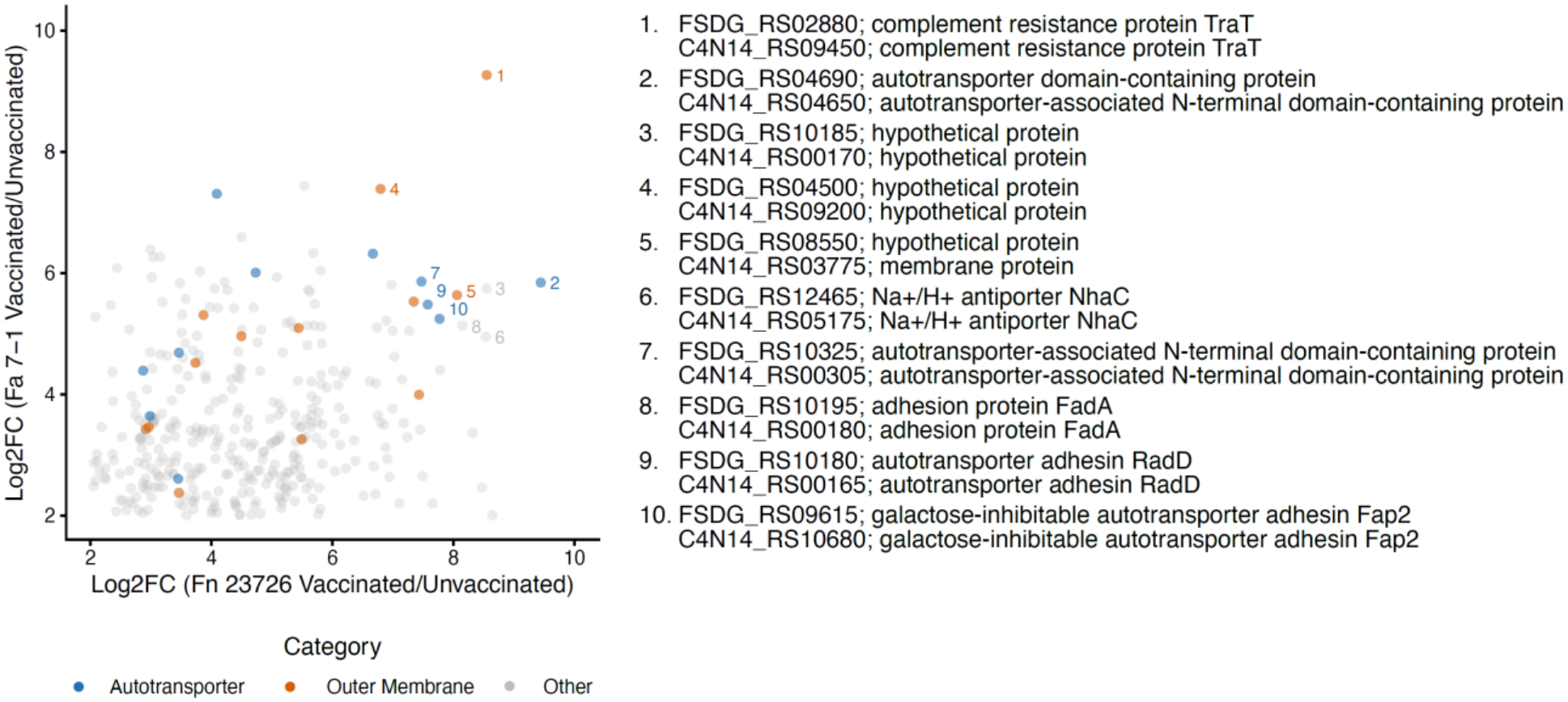
Comparison of enrichment for 1:1 orthologs between *Fa* 7-1 and *Fn* 23726 matched serum lysate pairings. The subset of 1:1 orthologs with significant positive differential enrichment (log_2_ fold change > 2, adj. *p* < 0.05) in matched serum lysate pairs by DEqMS analysis are shown. Blue points represent proteins identified with the keyword “autotransporter” and orange points represent proteins with outer membrane predicted localizations. The top 10 enriched orthologs are annotated with a number and labelled with the proteome ID and name of the respective orthologs in the legend.

Overall, these results provide strong evidence that, in mice, the antibody repertoire induced by whole-cell vaccination is predominantly strain-specific, although some shared targets are identifiable, in particular certain outer membrane autotransporter proteins.

### Human plasma is reactive to Fusobacterium, with higher reactivity to Fa 7-1 than Fn 23726

In testing the degree to which patients with gastrointestinal (GI) cancers are seroreactive to *Fusobacterium* spp., we used plasma samples from two independent cohorts, which we refer to as “GI Biobank” (colorectal, gastric, pancreatic, and unspecified GI; Canada) and “MICROCOSM” (colorectal cancer only; USA). These cohorts plus healthy control subjects were screened against *Fa* 7-1 and *Fn* 23726 lysates using indirect IgG/A/M ELISA. There was detectable seroreactivity to both *Fa* 7-1 and *Fn* 23726 across human samples, with large variation observed among individuals within each group (Fig. 5A/B). Additionally, both cancer patients and healthy individuals displayed significantly greater seroreactivity, on average, to *Fa* 7-1 compared to *Fn* 23726 (Fig 5A/B and Fig. S3). The preferential recognition of *Fa* 7-1 might suggest differences in exposure, or differences in inherent immunogenicity of these strains in humans.

**Figure 5.**
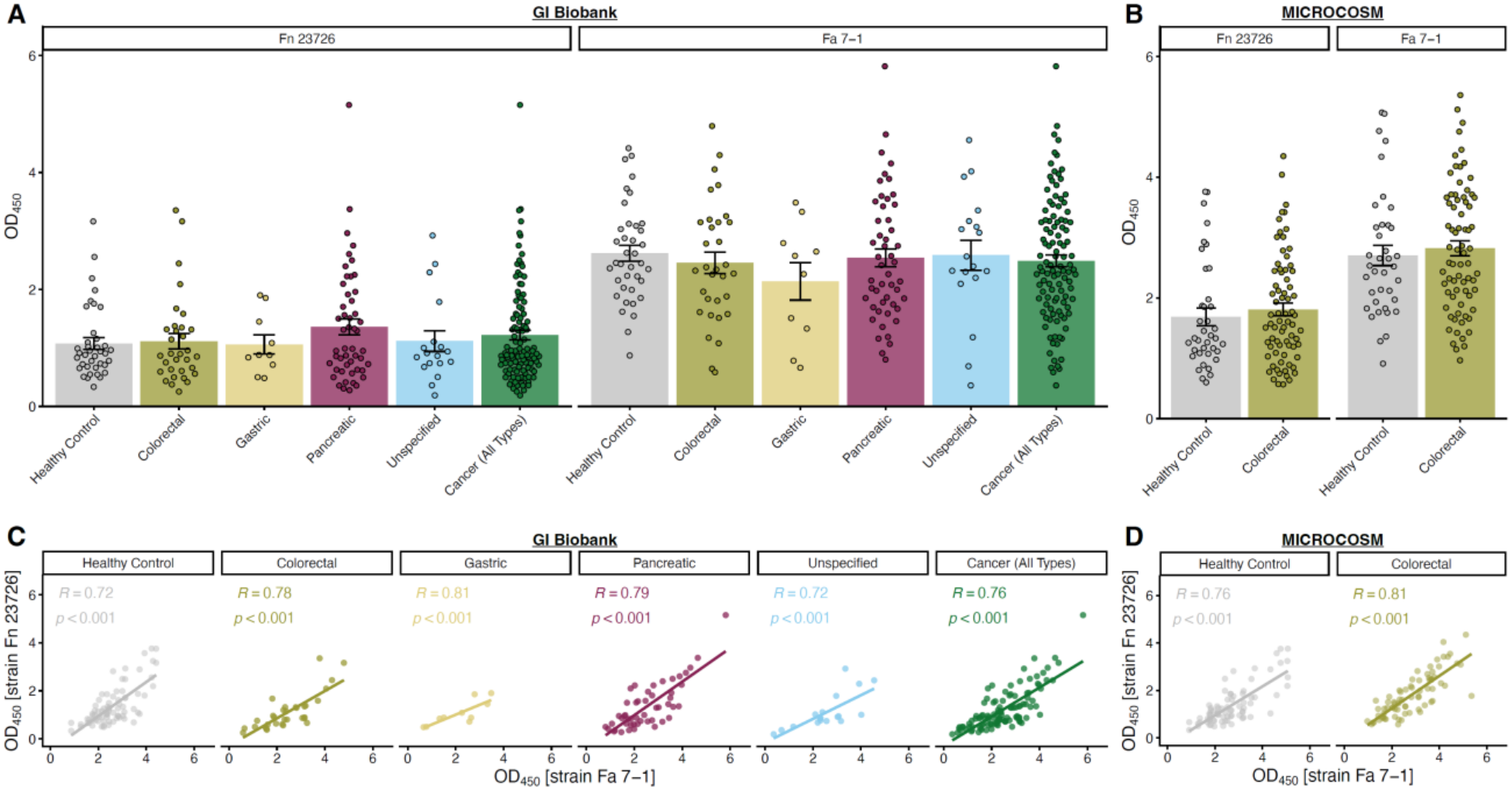
Human patients with gastrointestinal cancers and healthy individuals are seroreactive to *Fusobacterium* species. Indirect ELISA analysis was performed with plasma isolated from healthy controls or cancer patients from the GI Biobank or MICROCOSM cohorts. Points represent the mean OD_450_ of two technical replicates. **A)** Seroreactivity for healthy controls and cancer patients from the GI Biobank cohort and **B)** MICROCOSM cohort. Bars represent the mean, and error bars represent standard error of the mean. Statistical significance was tested by Dunnett multiple comparisons test (two-sided), with no differences observed. **C)** Correlation of seroreactivity in *Fn* 23726 and *Fa* 7-1 for healthy controls and cancer patients from the GI Biobank cohort and **D)** MICROCOSM cohort. *R* and *P* values were determined by Pearson correlation.

Although seroreactivity appeared stronger to *Fa* 7-1 than *Fn* 23726, seroreactivity to the two strains was nonetheless strongly correlated across all GI cancer patients and healthy individuals (Fig. 5C/D). This correlation may reflect cross-reactivity between these two strains in humans that is not seen in mice, or, more likely, historical exposure to both *Fa* and *Fn* variants in these individuals and therefore immunoreactivity to both species. Of note, there is no significant difference in the correlation slopes between groups, suggesting that a given group is not significantly more strain-biased than any other group.

### Autotransporters are prominent antibody targets in CRC patients

To identify *Fusobacterium* spp. antigens recognized by CRC patient antibodies, plasma from the two patients from each of the GI Biobank and MICROCOSM cohorts that were most highly reactive (HR) to *Fa* 7-1 and *Fn* 23726 were analyzed by IP-MS using the same workflow as was used for the vaccinated mouse cohort (Fig. 6) (Sup. Fig. 4). Given that for human studies it is not possible to create a confirmed *Fusobacterium*-unexposed control group, the only way we could denoise protein abundance values was to perform background subtraction using the no-plasma control condition from immunoprecipitations. After this step, we compared proteins identified in our human IP-MS data to those detected as having significant positive enrichment (adj. *p* < 0.05, log_2_ FC > 2) in vaccinated mice (Fig. 6A/C). The intersection of proteins enriched in vaccinated mice and detected in human samples include autotransporter adhesins Fap2 and RadD, as well as outer membrane proteins FomA and FadA. (Supplementary Table S2). Interestingly, for *Fa* 7-1, of 15 autotransporter proteins using mouse sera, 11 (73.3%) were immunoprecipitated using human plasma, and of 17 enriched outer membrane proteins enriched using mouse sera, 10 (58.8%) were immunoprecipitated using human plasma. Similarly, for *Fn* 23726, of 16 autotransporter proteins enriched using mouse sera, 15 (93.8%) were detected using human plasma, and of 26 outer membrane proteins enriched using mouse sera, 10 (88.5%) were detected using human plasma. Further, the proteins immunoprecipitated by antibodies from either human or mouse were consistent across individual samples, suggesting that a possible conserved subset of immunodominant microbial proteins are recognized by these hosts (Fig. 6B/D).

**Figure 6.**
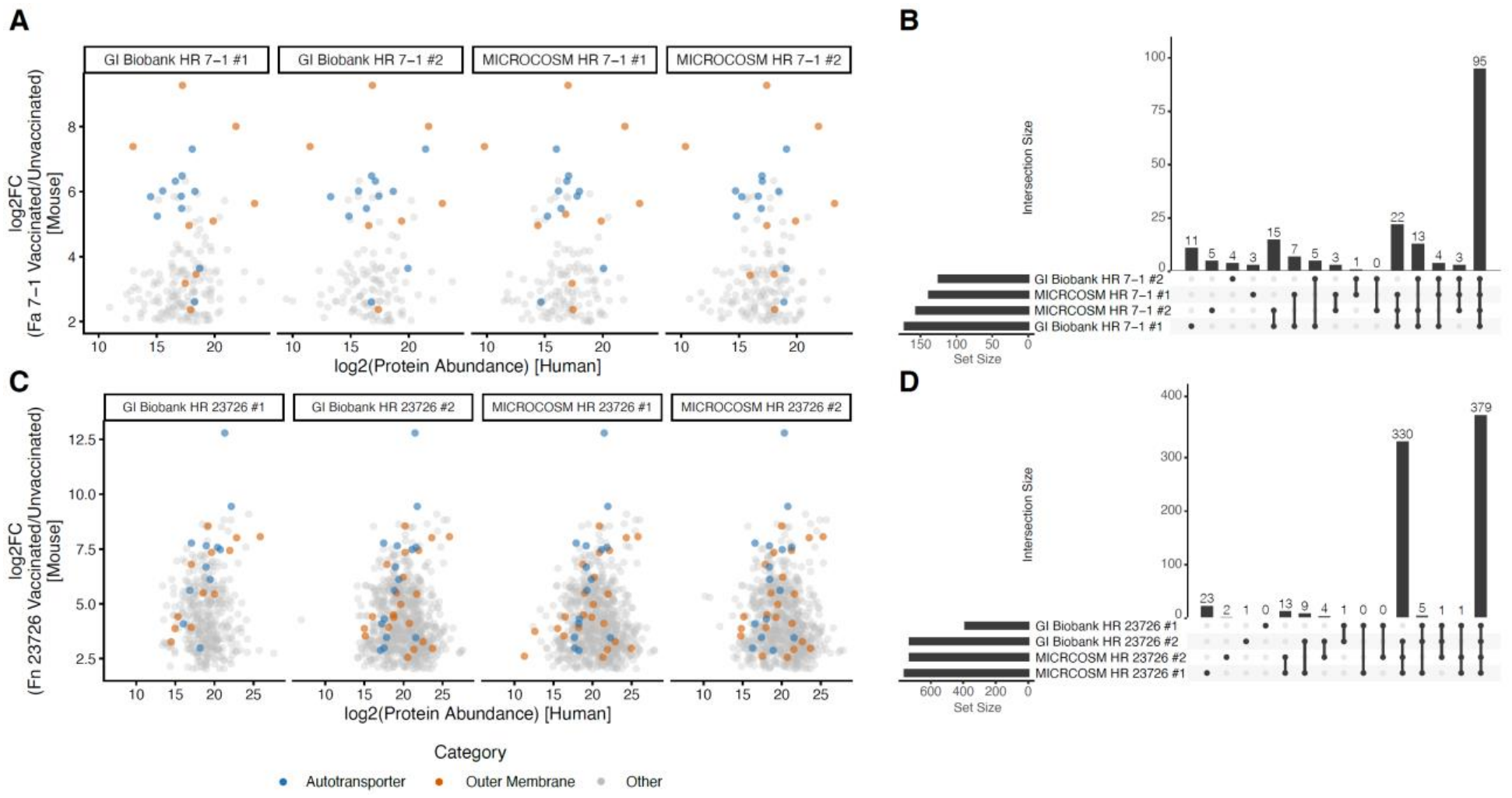
Proteins identified by IP-MS in highly reactive (HR) CRC patients, compared to enriched proteins identified in vaccinated mice. **A/C)** *Fusobacterium* proteins detected in IP-MS data of each *Fa* 7-1 **(A)** or *Fn* 23726 **(C)** highly reactive (HR) patient compared to significantly enriched proteins of each corresponding matched serum-lysate pair in mice. Blue points represent proteins identified with the keyword “autotransporter” present in their proteome entry protein name, and orange points represent proteins with outer membrane predicted localizations. **B/D)** Upset plots of proteins enriched in vaccinated mice and detected in human samples (log_2_ protein abundance > 0 for human data, log_2_ fold change [vaccinated/unvaccinated] > 2 and adj. *p* < 0.05 for mouse data) for *Fa* 7-1 **(B)** or *Fn* 23726 **(D)**. Most differentially enriched proteins were detected in all four human samples.

### Variability in cancer patient seroreactivity is independent of clinical factors

For human samples with available clinical data (*n* = 44 cancer cases from the GI biobank cohort), we tested for any relationship between the clinical factors (age at diagnosis, tumor type, stage [pT and pN], and histopathologic grade), target (*Fa* 7-1 or *Fn* 23726), and measured seroreactivity (adjusted OD). Only *Fa* and *Fn* “target” was identified as significantly related to the adjusted OD (*Fa* 7-1 having an estimated mean 1.3 units higher compared to *Fn* 23726, p = 2.29×10^-13^), after accounting for all other variables.

## Discussion

*Fusobacterium* spp. can cause problematic infections in various tissues and are increasingly recognized as opportunistic pathogens that play a role in CRC pathogenesis (34) . Previous work by others has aimed to identify immunodominant *Fusobacterium* antigens. Specifically, CRC patient sera have been shown to recognize discrete *Fusobacterium* protein bands by Western blot, with MS analysis of corresponding gel regions identifying candidate antigens, including FomA (30). However, because individual gel regions may contain multiple proteins, this approach cannot determine which specific proteins are responsible for antibody recognition. Therefore, unbiased, unequivocal, and comprehensive antigen screening approaches are needed.

Wang et al. (2016) previously reported elevated anti-*Fusobacterium* IgA and IgG responses in CRC patients, with IgA demonstrating greater diagnostic performance that was further improved when combined with the tumour markers CEA and CA19-9 (30). In another report, whole-cell *Fusobacterium* ELISA demonstrated elevated IgA and IgG responses in CRC patients relative to healthy controls, although substantial overlap between groups limited its diagnostic potential (35). These findings suggest that while circulating anti-*Fusobacterium* antibodies are readily detectable in CRC patients, measuring the cumulative antibody response to the repertoire of *Fusobacterium* whole-cell antigens may not adequately capture disease-associated differences in humoral recognition. In future studies, characterization of responses to select, immunodominant antigens, such as those we have identified in the present study, may provide greater diagnostic utility.

In another interesting report, analysis of antibodies against 11 predefined *Fusobacterium* proteins revealed recognition of particular antigens among CRC patients (36). Many of these proteins correspond to top hits in our IP-MS data, suggesting that immunodominant proteins may be better indicators of clinical correlations. For example, individuals with stage III/IV CRC were more likely to have reactivity to three or more of the *Fusobacterium* antigens they tested (defined in their data by ID), and reactivity to Fn1893 (similarity to *Fa* 7-1 FSDG_RS06905 and *Fn* 23726 C4N14_RS03615) was significantly associated with CRC-specific mortality (36). Therefore, our data provide a comprehensive list of immunodominant antigens which may be well suited for further investigation of clinical correlations and may have potential to be serology-based biomarkers.

Our findings indicate that whole-cell vaccination elicits predominantly strain-specific responses. This is in agreement with previous studies which have highlighted that within *Fusobacterium* spp. there is extensive antigenic diversity, such that >60% of monoclonal antibodies generated in response to killed whole-cell vaccination only recognize a single strain (37). Overcoming such lack of cross-reactivity is a major challenge for development of *Fusobacterium* diagnostic assays and immune-based interventions.

Antibodies targeting the immunodominant *Fusobacterium* antigens identified in our experiments are markers of *Fusobacterium* exposure, however, it is not known whether they have protective efficacy. Anti-*Fusobacterium* IgG positivity has recently been associated with poor cancer outcomes (38), suggesting that seroreactivity may indicate risk due to exposure, but not necessarily protective immunity. Similarly, with *H. pylori* infection, despite the presence of strong antibody responses, bacterial clearance is limited, and control of infection has been associated with cellular rather than humoral immunity (39). Therefore, there is a need to further evaluate the humorally immunodominant *Fusobacterium* antigens identified in our study for their relevance to tumor colonization, and there is also a need to deeply explore the cellular immune response, not just the humoral immune response, to *Fusobacterium* spp.

Our IP-MS results demonstrated that the anti-*Fusobacterium* antibody response in vaccinated mice and naturally exposed humans was predominantly directed to outer-membrane proteins, and to an even greater extent, autotransporters. Outer membrane proteins, including OmpA family proteins, have key pathological roles including the mediation of host cell attachment and adherence, and play primary roles in colonization, host cell infection, and immune evasion (40). OmpA family proteins are conserved across some *Fusobacterium* spp., and their abundance on bacterial surfaces make them accessible antibody targets (40). Another interesting candidate, the complement resistance protein TraT, helps bacteria evade immune clearance by interfering with the complement pathway. Together, these immunodominant outer membrane proteins are indeed relevant candidate antigens for vaccine development, although they are not well characterized in *Fusobacterium* spp. and warrant further exploration. As a general category, autotransporter proteins are attractive antigens for vaccine formulations aimed at preventing *Fusobacterium* tumor colonization. Since *Fusobacterium* tumor localization is known to be mediated, at least in part, by Fap2 and RadD (17,18), evoking a neutralizing antibody response to these proteins may serve to block bacteria/tumor interactions, and thereby prevent colonization by *Fusobacterium* of the tumor niche. This may be critical given that *Fusobacterium* is immunosuppressive (21,27–29) and the host-microbe unit may be highly resistant to immune based interventions once established. Preventing colonization is likely to be a difficult task however, as there is functional redundancy in the tumor adhesion mechanisms used by *Fusobactrium* spp. Anti-*Fusobacterium* vaccines comprising adhesin libraries, perhaps in an mRNA-LNP delivery format, may be best suited to this indication. A high-valency antigen library of this type, comprising adhesins that differ across strains, would help ensure broad protection.

## Conclusion

We evaluated vaccine-induced murine, and naturally-occurring human seroreactivity to two distinct *Fusobacterium* spp. including *Fusobacterium animalis*, the species most strongly linked to CRC. This unbiased framework is readily extendable to the identification of key antigen targets of antibody responses in other pathogens. We observed strong strain-specificity of anti-*Fusobacterium* antibody responses following whole-cell vaccination in mice, and, in humans, a bias toward *Fa* 7-1 immuno-reactivity. We also establish autotransporters as a humorally immunodominant subset of *Fusobacterium* proteins which are immune biomarkers and candidate antigens for vaccine development. Overall, our data present an unbiased, comprehensive evaluation of the anti-*Fusobacterium* humoral immune response.

## Materials & Methods

### Mice

Female C57BL/6J-A0201 (C57BL/6J-Mcph1^Tg(HLA-A2.1)1Enge^/J) and C57BL/6J mice were purchased from Jackson Laboratory and allowed to acclimate for > 7 days following arrival. Mice were 7-8 weeks of age at the beginning of experiments. All experiments involving animals were performed within the BC Cancer Animal Resource Centre (ARC) under specific pathogen-free conditions and with approval from the UBC Animal Care Committee (A21-0198, approved Oct 26, 2021).

### Fusobacterium culture

All *Fusobacterium* spp. culturing was performed under anaerobic conditions (10% CO_2_, 10% H_2_, 80% N_2_) at 37°C in a Baker Ruskinn Concept 500 anaerobic chamber. From 16S-sequence verified cryostocks (stored at -80°C), *Fusobacterium* spp. [*Fa* 7-1 or *Fn* 23726] were streaked onto Brucella Blood Agar (BRU) plates (Anaerobe Systems, Cat. #AS-141) and incubated for 2 days. A single colony was used to inoculate 5mL of de-gassed, filter-sterilized Wilkins-Chalgren broth (Thermo Scientific, Cat. #CM0643B). After ∼24-26 h of growth, OD_600_ values were measured on a Molecular Devices Versamax microplate reader from 200µL duplicates of each culture to verify cultures had achieved stationary phase. Cultures were harvested at OD_600_ = 0.85 ± 0.10 [*Fa* 7-1] and 1.01 ± 0.11 [*Fn* 23726] (values are reported as mean ± SD). A 2µL sample of stationary phase culture was then used to inoculate in 5mL of Wilkins-Chalgren broth. After ∼16-17 h of growth, OD_600_ values were measured to verify cultures had achieved late log phase. Cultures were harvested at OD_600_ = 0.69 ± 0.09 [*Fa* 7-1] and 0.70 ± 0.16 [*Fn* 23726].

The cultures were combined, then centrifuged at 3000×g for 5 mins at RT and resuspended in 5mL of de gassed D-PBS (MgCl_2_+, CaCl_2_+) (Thermo Scientific Cat. # 14040117). This wash was repeated twice. All OD_600_ values were blank-subtracted and path length adjusted using the correction factor of 0.596.

### O_2_-killed Fusobacterium preparation and vaccination

*Fusobacterium* was cultured as described above. Cultures were combined as necessary to obtain sufficient bacteria, then centrifuged and resuspended in D-PBS (MgCl_2_-, CaCl_2_-, non-degassed). Centrifugation and resuspension were repeated for a second wash, and OD_600_ was measured. Bacteria were then transferred to a T25 flask with a gas-permeable lid and incubated in aerobic conditions at RT for ∼24 h, then aliquoted and stored at -80°C. Spread plating was performed before and after O_2_-killing and showed >99% killing achieved. C57BL/6J-A0201 mice were prime-boost vaccinated with 5×10^6^ CFU equivalents (i.e. the CFU value of the equivalent amount of live bacteria) of O_2_ -killed *Fa* 7-1 *or Fn* 23726 intramuscularly (20µL per mouse). Sera for use in hemagglutination experiments was obtained using a modified protocol, whereby non-transgenic C57BL/6J mice were prime vaccinated with 2.5×10^8^ CFU equivalents of O_2_-killed *Fa* 7-1 (100µL per mouse) and then 21 days later boost vaccinated with 1×10^8^ CFU equivalents of O_2_-killed *Fa* 7-1 (100µL per mouse) intravenously.

### Serum isolation

At experimental endpoint mice were euthanized by isoflurane followed by CO_2_ inhalation, and whole blood was immediately collected via cardiac puncture. Whole blood was placed in an SST microtainer tube (BD, Cat. #365967), clotted for 30-60 mins at RT, and then placed on ice/at 4°C. To isolate serum, whole blood was centrifuged at 2000×g for 10 mins at 4°C and the supernatant/upper phase (corresponding to serum) was transferred to a new tube and stored at -80°C.

### Fusobacterium lysate preparation

Bacterial pellets were resuspended in 1% NP-40 lysis buffer (1% NP-40, 50 mM HEPES, 150mM NaCl, 0.5mM CaCl_2_, 2.5mM MgCl_2_, 100µg/mL lysozyme, 5U/mL DNase I (Thermo Fisher, Cat#90083), plus EDTA-free protease inhibitor (Roche, Cat#11836170001)), at a ratio of 1mL buffer per 1 gram of pellet. Samples were sonicated on ice using a QSonica Q125 ultrasonic probe sonicator (20 kHz frequency, 50% amplitude) with a cycle of 10 s sonication followed by 10 s rest. The total energy delivered was calculated using Energy (J)= [Volume (uL) - 33.6]×1.8^-1^(41). Sonicated ampoules were centrifuged at 12,000×g for 10 mins at 4°C. The clarified supernatant was filter sterilized through a 0.22 µm filter. Lysate was quantified using the Qubit Protein quantification kit (Invitrogen Cat. #A50668) according to manufacturer protocols. Lysate was stored at -80°C until use.

### Human plasma samples

*GI Biobank Cohort:* Human plasma was collected between December 2019 and February 2024 from 114 patients diagnosed with various GI cancer subtypes. For the purposes of this project, 2-20µL of patient plasma was utilized per sample, per experiment, alongside 2-20µL of healthy control peripheral blood plasma samples (StemCell Technologies, Cat. #70094). All samples were stored at -80°C. (Research ethics board certificate number: H19-01996).

*MICROCOSM Cohort:* Plasma was collected from participants in MICROCOSM, an international prospective study of patients with CRC, which examines the role of the microbiome in CRC pathogenesis, response, resistance and toxicity to therapies, and how other factors, including lifestyle and diet, impact the CRC microbiome. The specimens analyzed in this study were all collected from patients who consented to participate in research under Dana-Farber (DFCI)/Harvard Cancer Center Protocol 03-189. Samples were processed and stored at -80° C.

### Enzyme-linked immunosorbent assay (ELISA)

MaxiSorp plates (Thermo Scientific, Cat. #439454) were coated with 2μg/mL of *Fusobacterium* spp. [*Fa* 7-1 or *Fn* 23726] lysate in ELISA phosphate coating buffer (Invitrogen, Cat #CB07100) and incubated overnight at 4°C. Plates were washed with ELISA Wash Buffer (Invitrogen, Cat. #WB01), then blocked with ELISA Assay Buffer (Invitrogen, Cat. #DS98200) and incubated at RT for 2-4 h. Plates were washed and serum from whole-cell, O_2_-killed *Fa* 7-1 or *Fn* 23726 vaccinated mice, unvaccinated C57BL/6J-A0201 controls, or plasma from CRC patients, and healthy individuals were diluted to a final concentration of 1/2000 in ELISA Assay Buffer, added to wells in duplicate and incubated overnight at 4°C. Plates were washed and incubated for 2-2.5 h at RT with 0.4 µg/mL HRP-conjugated secondary antibody (diluted in ELISA Assay Buffer). Donkey anti-mouse IgG (Invitrogen, Cat. #A16017) was used for mouse, and goat anti-human IgG/M/A (Invitrogen, Cat. #A18847) was used for human samples. Following washing, TMB substrate (Thermo Scientific, Cat. #34028) was added and reactions were developed at RT for 8 mins (mouse), or 5 mins (human), then stopped with ELISA stop solution (Invitrogen, Cat. #SS03/04). Absorbance at OD_450_ was measured immediately on a Molecular Devices Versamax microplate reader. Values were blank and path length adjusted. All buffers were diluted to 1× using UltraPure dH_2_O (Invitrogen, Cat. #10977023). All washes were performed three times.

### Haemagglutination assay

*Fusobacterium* was cultured and washed as described above. *Fusobacterium* pellets were thawed then resuspended in D-PBS to an OD_600_ of 8, 4, and 2 and aliquoted. Pooled serum from vaccinated C57BL/6J mice was heat-inactivated at 56°C for 30 min. 50µL of *Fusobacterium* was incubated with 50µL of D-PBS 50 mM EDTA (25 mM final) (Thermo Fisher, Cat. #15575020), or 1/5 dilution of pooled, heat-inactivated serum from vaccinated mice (1/10 final) for 30 mins at RT. 10% washed, packed sheep red blood cells (RBCs) (Cedarlane, Cat. #ISHRBC10P15ML) were diluted to 2% in D-PBS. 50µL of each *Fusobacterium* condition was added to RBC aliquots (1% final) and mixed by pipetting. D-PBS was added to RBC only control wells. RBCs were incubated with *Fusobacterium* for 2 h at RT. The plate was imaged after 2 h on a BioRad ChemiDoc imaging system. D-PBS (MgCl_2_+, CaCl_2_+) was used throughout.

### Immunoprecipitation

Immunoprecipitation (IP) using Protein A/G paramagnetic beads was performed using Pierce Classic Magnetic IP/Co-IP kit (Cat#88804) according to the manufacturer’s guidelines with minor modifications. 500µg of total protein lysate [*Fa* 7-1 or *Fn* 23726] was combined with 25µL of appropriate serum samples from C57BL/6J-A0201 mice vaccinated with whole-cell, O_2_-killed *Fa* 7-1 or *Fn* 23726, unvaccinated mouse models, or plasma from CRC patients. Next, cOmplete Mini EDTA-free protease inhibitor was added to the IP Lysis/Wash Buffer to 1× and used to dilute the lysate-antibody mixture to a final volume of 500µL. Samples were incubated overnight at 4°C with end-over-end mixing. IP was completed according to the manufacturer’s protocol. After collecting and neutralizing the immunoprecipitated antigen, cOmplete Mini, EDTA-free protease inhibitor was dissolved in D-PBS and added to the eluates at a final concentration of 1×. Eluates were stored at -80 °C.

### SDS-PAGE gel electrophoresis

*Fusobacterium* lysates were prepared as described above and diluted to 10-20µg of total protein per lysate lane. Laemmli buffer (4×) (BioRad, Cat. #1610747) supplemented with 2-mercaptoethanol (1.42 M final) (BioRad, Cat. #1610710) was added to the lysate and immunoprecipitated protein samples at a 1:3 volume ratio. Samples were briefly vortexed, centrifuged, and heated at 70°C for 10 min. 10µL of each sample was loaded on a 15-well 4-15% mini-PROTEAN TGX Precast protein gel (BioRad, Cat. #4561086) alongside the HI-Mark pre-stained protein standard (Invitrogen, Cat. # LC5699). Samples were run at 50V for 15 mins, then 150V for 35 mins in 1× Tris/Glycine/SDS running buffer (BioRad, Cat. #1610732). Following electrophoresis, gels were washed three times with 100mL of Milli-Q water by 1 min of heating (microwave, ∼960W) followed by 1 min rocking. Gels were stained with 40mL SimplyBlue SafeStain (Invitrogen, Cat# 465034), heated for 45 s, and incubated with rocking for 5 min. Gels were then rinsed with 100mL Milli-Q water with rocking for 10 min. For final destaining, gels were incubated in 40mL of 20% NaCl solution for 5-10 mins and imaged using a Bio-Rad ChemiDoc imaging system.

### Mass spectrometry

Eluates were stored at -80°C and thawed on ice. 10µL of 1 M HEPES pH 8 was added to each sample and mixed to neutralize the pH (pH approximately 7-8). 1µL of 1 M IAA was added to each sample and mixed, then samples were incubated for 30 mins at RT in the dark. 0.5µL of 1M DTT was added to quench the alkylation reaction. SP3 beads were prepared by mixing 10µL of each bead type per sample then placed on a magnetic rack for 1 min. Supernatant was discarded and the beads were washed with 200µL of HPLC water. Supernatant was again discarded and beads were resuspended in 10µL of HPLC water. 12µL of beads were added to each sample and pipette mixed, followed by 112µL of 100% EtOH and pipette mixing. Samples were incubated at 24°C, 1000 rpm for 5 min. The tubes were removed from the thermomixer and placed on a magnetic rack for 1 min, then the supernatant was removed and discarded. The beads were washed three times with 200µL of 80% EtOH, removing the supernatant to waste each time, then the beads were allowed to air dry for 5 min. 20µg of ThermoFisher Trypsin/LysC was resuspended in 200µL of 0.2 M HEPES, pH 8.0, and 10µL of enzyme (0.1µg) was added to each sample. Beads were resuspended by pipette mixing after the addition of 90µL HPLC water and incubated for 18 h at 37°C and 1000 rpm of shaking.

Samples were placed on a magnetic rack for 1 min and the supernatant was transferred to a new tube containing 11µL of 10% trifluoroacetic acid and mixed. Stage tips were prepared using 4 punches of C18 and conditioned with 100µL of 0.1% trifluoroacetic acid in HPLC water, followed by two 100µL washes of 0.1% trifluoroacetic acid in acetonitrile. 50% of the samples (55µL) were added to the columns and rinsed with 200µL of 0.1% formic acid in water. Samples were eluted with two washes of 100µL of 0.1% formic acid in 80/20 HPLC acetonitrile/water by centrifuging at 1500×g for 5 min. Samples were dried by speed vac and stored at –80 °C.

LC-MS/MS analysis was performed on a Thermo Fisher Scientific Orbitrap Astral Zoom mass spectrometer operating in positive nanoelectrospray ionization (NSI) mode with a spray voltage of 1,800 V and an ion transfer tube temperature of 280°C over a 45 mins method duration. Full-scan MS1 spectra were acquired in profile mode using the Orbitrap analyzer at a resolution of 240,000 (at m/z 200) across a precursor range of m/z 380–980. Data-independent acquisition (DIA) MS2 scans were acquired in centroid mode using the Astral analyzer across a fragment mass range of m/z 150–2,000. Precursor isolation was conducted using 300 non-overlapping contiguous isolation windows of 2 m/z width. Ions were fragmented by higher-energy collisional dissociation (HCD) at a normalized collision energy of 25%. DIA MS2 accumulation parameters were configured with a maximum injection time of 3 ms and an absolute AGC target of 50,000 with precursor pre-accumulation enabled.

### Proteomics data analysis

Raw files were processed with DIA-NN (v2.5) (42) using a library-free workflow. In this workflow, a spectral library was generated directly from the protein sequence database, using deep-learning-based prediction of precursor and fragment ion properties. Searches were performed against a composite database of *Mus musculus* or homo sapiens plus either NZ_CP007062 for the *Fa* 7-1 lysate samples and NZ_CP028109 for the *Fn* 23726 lysate samples supplemented with reverse decoy sequences and common contaminants. Enzyme specificity was set to trypsin with up to one missed cleavage, and peptides of 7–35 amino acids were considered. Precursor charge states were constrained to +2 through +4 across a precursor m/z range of 380–980. Protein N-terminal methionine excision was allowed, and carbamidomethylation of cysteine was set as a fixed modification. Mass tolerances were set to fixed limits of 5 ppm for MS1 and 10 ppm for MS2 scans, with a scan window radius of 10. Match-between-runs was disabled, and precursors were re-annotated against the FASTA database. Identifications were filtered at 1% FDR at both the precursor level (Global.Q.Value ≤ 0.01) and the protein-group level (Global.PG.Q.Value ≤ 0.01). Precursor-level intensities were aggregated to protein-group level and normalized using the R package iq (v1.3.3).

We loaded the protein abundance matrix tables into R (v4.6.1). Proteins only quantified by a single peptide were removed due to low confidence quantifications. Protein abundance values for all samples were de-noised by subtracting, on the linear scale, the values observed in the no-serum (mouse) or no-plasma (human) controls. The results were filtered to *Fusobacterium* proteins (murine and human proteins removed).

In the mouse data, missing values for proteins were assumed to be missing not at random, and were imputed by sampling from a normal distribution based on the observed values in that sample, centered at 1.8*sd below the mean +/-0.3*sd (43) . Differential enrichment analysis was performed using the DEqMS R package (v1.30.0) (31) with 3 classes (*Fa* 7-1 vaccinated, *Fn* 23726 vaccinated, or unvaccinated control), with each lysate set analyzed separately. Contrasts of interest (*Fa* 7-1 vaccinated vs. unvaccinated control, or *Fn* 23726 vaccinated vs unvaccinated control) were then output for subsequent visualization/analysis. Heatmaps, showing log_2_ protein abundances, were generated using the *pheatmap* R package (v1.0.13) (44), with clustering for both row and columns enabled. Protein localization was determined using PSORTb using gram-negative bacteria settings and “final localization” prediction (v3.0.3) (45). For homolog analysis, reciprocal best hits were identified using the “easy-rbh” function of *MMseqs2* (v18.8cc5c) (33) with default settings, and the two reference proteomes NZ_CP007062 (*Fa* 7-1) and NZ_CP028109 (*Fn* 23726) were used as inputs.

### Statistical analyses

One-way ANOVA, paired *t* tests, Benjamini-Hochberg and Tukey HSD multiple test correction were performed using R (v4.6.1). Dunnett’s multiple test correction was performed using the *DescTools* R package (v0.99.60) (46) following a significant result from one-way ANOVA. Wilcoxon rank-sum tests were performed using wilcox.test in R (v4.6.1). Pearson correlations were performed using stat_cor command from the *ggpubr* R package (V1.0.0). Detection of slope changes were performed using emtrends command from the *emmeans* R package (V2.0.4). Upset plots were generated using the *UpSetR* R package (v1.4.1) (47). All other plots were generated using the *ggplot2* R package (v4.0.3) (48)

### Analysis of clinical correlates

A linear mixed-effects model of adjusted OD was used with target, age at diagnosis, tumor type, stage (pT and pN), and histopathologic grade as fixed effects and a random intercept for patient, accounting for the two measurements (one per target) from each patient. The lmer function from the lmerTest package in R was used to fit the model, with fixed effects assessed using Type II ANOVA with Satterthwaite’s method to approximate degrees of freedom.

## Data availability

The mass spectrometry proteomics data have been deposited to the ProteomeXchange Consortium via the PRIDE (49) partner repository with the dataset identifier PXD088561.

## End Matter

### Author Contributions

This manuscript was written without AI assistance. Writing - P.J., C.A.D., T.S.L and N.J.P.V.; Review and Editing, P.J., C.A.D., T.S.L., G.L.N., M.G., G.B.M., S.D.B., and R.A.H.; Conceptualization, P.J., C.A.D. and R.A.H.; Methodology, P.J., C.A.D., T.S.L., N.J.P.V., G.L.N., G.B.M, S.D.B. and R.A.H; Investigation, P.J., C.A.D., T.S.L., and N.J.P.V.; Formal analysis, P.J., C.A.D., T.S.L., G.L.N., S.D.B., R.A.H; Software, C.A.D, G.L.N, and S.D.B.; Visualization, P.J., C.A.D., T.S.L. and S.D.B.; Validation, P.J.; Resources, W.T., L.K.B., K.N, M.G., and D.S.; Data Curation, P.J, C.A.D., G.L.N., S.D.B.; Supervision, C.A.D., S.D.B., R.A.H.; Funding Acquisition, R.A.H.

## Acknowledgments

This work was supported by Cancer Research UK (C54768/A29062). This work was also supported by the Canadian Glycomics Network (GlycoNet), a member of the Networks of Centres of Excellence Canada program, and Michael Smith Health Research BC. We thank Dr. Emma Allen-Vercoe (University of Guelph) for providing *Fa* 7-1.

---

**Supplementary Figure S1.**
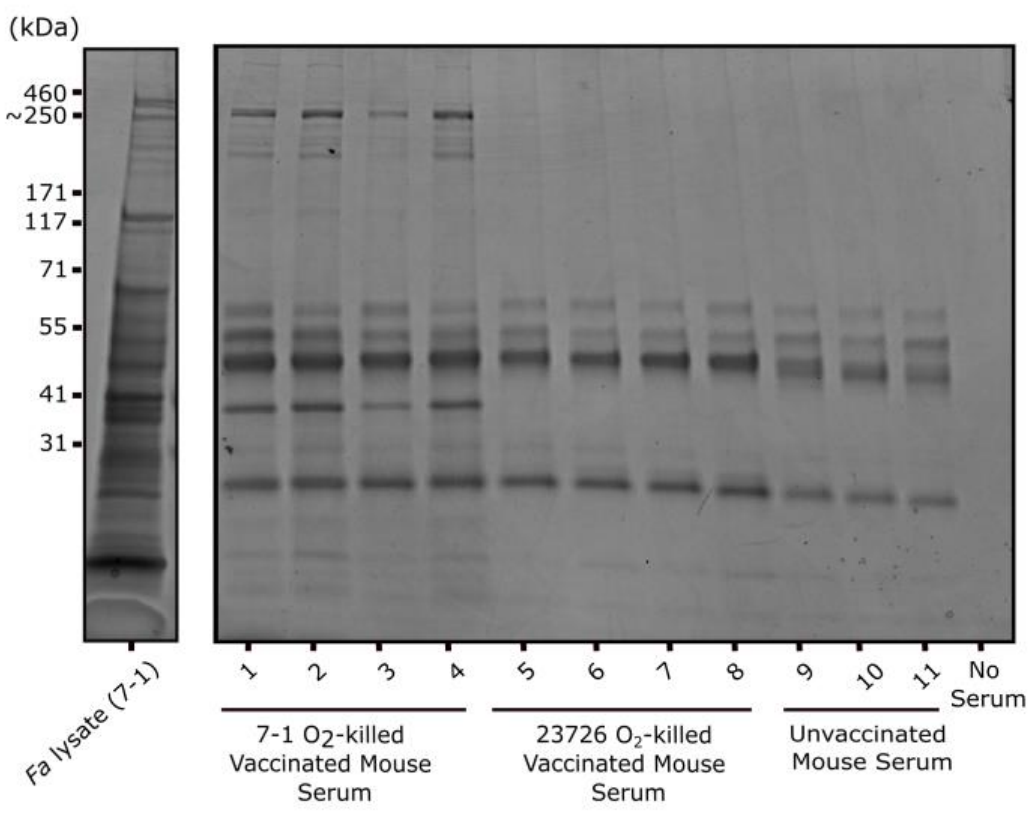
Strain-specific enrichment of *Fa* 7-1 proteins in immunoprecipiations using sera from whole-cell *Fusobacterium* vaccinated mice. SDS-PAGE analysis of *Fa* 7-1 lysate input and immunoprecipitated (IP) eluates. IP eluates were generated using *Fa* 7-1 lysate and serum from individual, *Fa* 7-1- or *Fn* 23726-whole cell vaccinated mice. Gel images show *Fusobacterium* lysate loaded at 10-20µg of protein (left lane), as well as 10µL of individual *Fa* 7-1-vaccinated (lanes 1-4), *Fn* 23726-vaccinated (lanes 5-8), and unvaccinated mice sera (lanes 9-11). A no serum control was also included. Molecular weights are indicated in kDa.

**Supplementary Figure S2.**
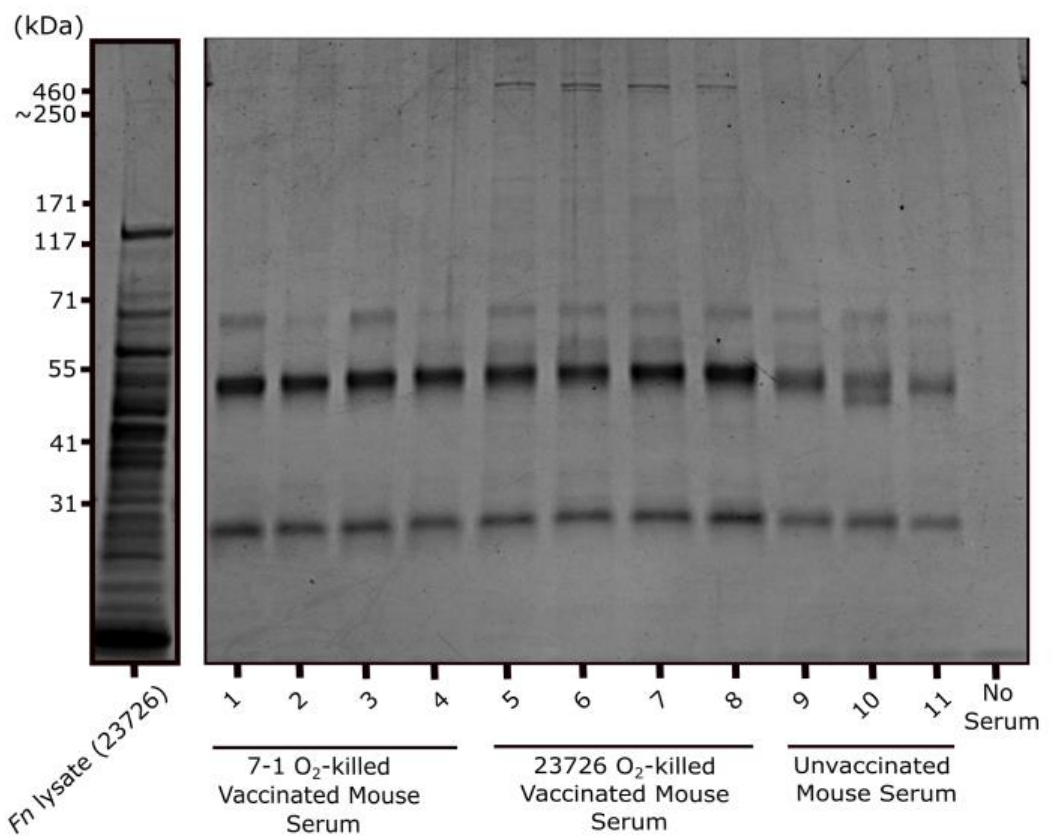
Strain-specific enrichment of *Fn* 23726 proteins in immunoprecipiations using sera from whole-cell *Fusobacterium* vaccinated mice. SDS-PAGE analysis of *Fn* 23726 lysate input and immunoprecipitated (IP) eluates. IP eluates were generated using *Fn* 23726 lysate and serum from individual, *Fa* 7-1- or *Fn* 23726-whole cell vaccinated, mice. Gel images show *Fusobacterium* lysate loaded at 10-20µg of protein as well as 10µL of individual *Fa* 7-1-vaccinated (lanes 1-4), *Fn* 23726-vaccinated (lanes 5-8) vaccinated, and unvaccinated mice sera (lanes 9-11). A no serum control was also included. Molecular weights are indicated in kDa.

**Supplementary Figure S3.**
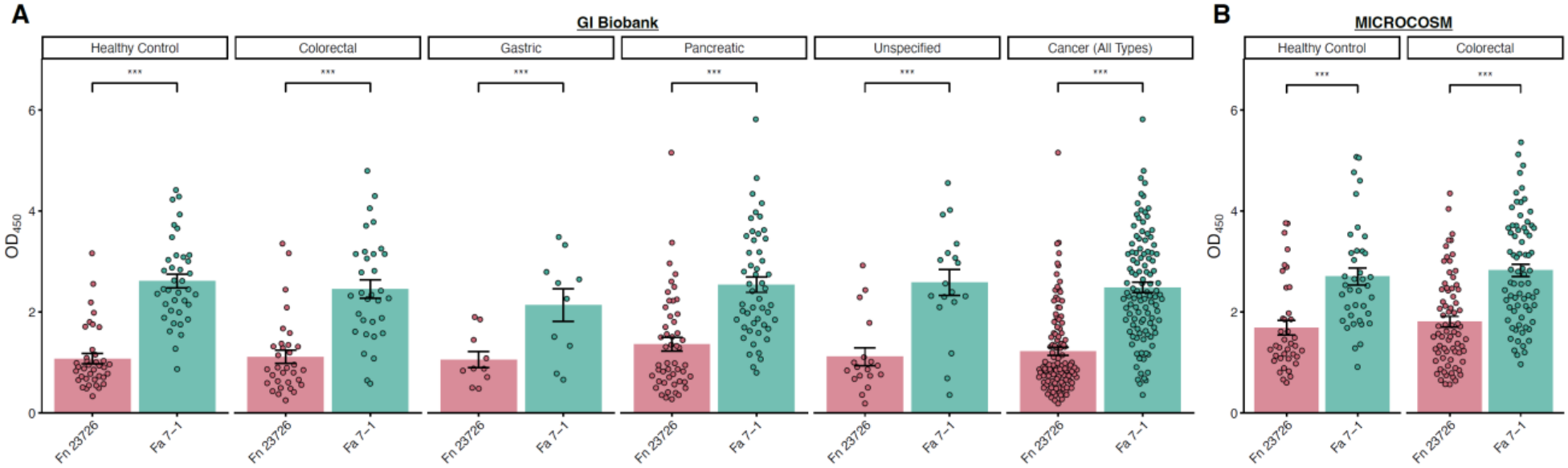
Seroreactivity to *Fn* 23726 and *Fa* 7-1 in healthy individuals and cancer patients. Indirect ELISA analysis was performed with plasma isolated from healthy controls or cancer patients from the **A)** GI Biobank and **B)** MICROCOSM cohorts. Points represent the mean OD_450_ of two technical replicates. Bars represent the mean and error bars represent standard error of the mean. *P* values were determined by paired *t* test with Benjamini-Hochberg multiple test correction (***, p ≤ 0.001). Same source data as in Figure 5A.

**Supplementary Figure S4.**
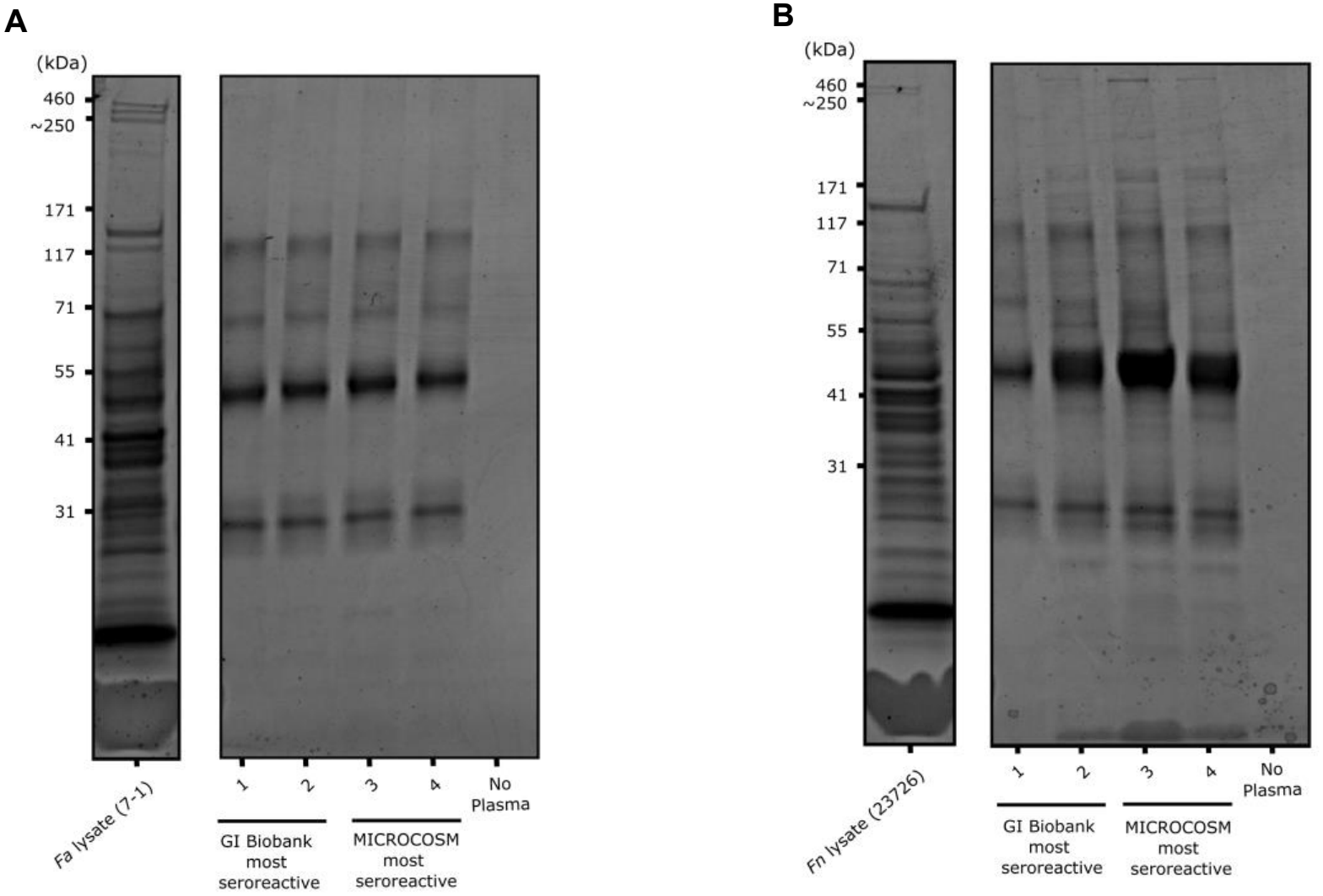
Immunoprecipitation reveals enrichment of *Fusobacterium* proteins in highly reactive CRC patients. SDS-PAGE analysis of human immunoprecipitation (IP) eluates. IP eluates were generated using plasma from highly seroreactive CRC patients across the GI Biobank (lanes 1-2) and MICROCOSM (lanes 3-4) cohorts. Gel images show *Fusobacterium* lysate loaded at 10-20µg of protein, as well as 10µL of plasma from the two highest GI Biobank and two highest MICROCOSM **(A)** *Fa* 7-1 seroreactive or **(B)** *Fn* 23726 seroreactive CRC patients. A no plasma control was also included. Molecular weights are indicated in kDa.

**Supplementary Table S1. Vaccinated mice differential enrichment of 1:1 orthologs between *Fa* 7-1 and *Fn* 23726**.

**Supplementary Table S2. Enriched proteins in vaccinated mice and detected proteins in human samples**.

**Supplementary File S1. Protein abundance matrices for all MS runs**.

